# *Enterobacter* sp. SA187 induces early flowering time on *Arabidopsis thaliana* under low nitrate conditions

**DOI:** 10.64898/2026.11.30.769692

**Authors:** Bérengère Decouard, Amina Ilyas, Caroline Mauve, Axel de Zélicourt

## Abstract

Nitrogen (N) availability is a major determinant of plant growth, metabolism, and developmental transitions, including flowering time. Beneficial plant-associated microorganisms have emerged as promising tools to improve plant adaptation to N limitation, yet the molecular mechanisms underlying these interactions remain incompletely understood. This study investigates how the beneficial bacterium *Enterobacter* sp. SA187 (SA187) influences flowering time in *Arabidopsis thaliana* under low N availability.

Multi-omics integration of metabolomic and transcriptomic analyses identified molecular signatures that distinguish SA187-inoculated from mock-inoculated plants. Alongside enrichment of stress- and phytohormone-related pathways, flowering and reproductive development emerged as significantly enriched biological processes in shoots. Key flowering regulators such as *SEPALLATA3, FLP2* and *COL1* were among the transcripts associated with SA187 inoculation.

Phenotypic analyses demonstrated that these molecular signatures were accompanied by accelerated flowering, increased stem elongation, and enhanced reproductive performance, including higher flower and silique production under low nitrate conditions. Bolting kinetics confirmed that SA187 significantly promoted the transition to flowering in both wild-type and the ethylene-insensitive *ein2-1* mutant, suggesting that this developmental response is independent of ethylene signalling.

Together, our results show that SA187 promotes coordinated metabolic and transcriptional reprogramming under low nitrate and identify flowering-associated molecular signatures linked to improved reproductive development. These findings provide new insights into how beneficial bacteria influence plant developmental strategies under nutrient limitation and highlight multi-omics integration as a powerful approach for identifying biomarkers associated with beneficial plant–microbe interactions.

## Introduction

Nitrogen (N) is an essential macronutrient for plants and a major factor limiting plant growth and productivity. Beyond its role as a nutrient, N availability acts as an important signal regulating plant metabolism, stress responses, and developmental transitions (Stitt, 1999; Tegeder and Masclaux-Daubresse, 2018). Under N-limiting conditions, plants undergo extensive molecular and physiological reprogramming, including changes in gene expression, primary metabolism, carbon allocation, and developmental strategies (Kiba and Krapp, 2016; Sanagi et al., 2021). Efficient N nutrition relies on the coordination of N uptake, assimilation, and remobilization processes, which together maintain metabolic homeostasis and contribute to improved nitrogen use efficiency (NUE) (Chen et al., 2020; Masclaux-Daubresse et al., 2010). In addition, N availability influences plant responses to environmental constraints and modulates developmental transitions, including the transition from vegetative to reproductive growth. For instance, high N fertilization generally promotes vegetative growth and delays flowering, whereas N starvation has been associated with accelerated flowering and reduced reproductive output (Cho et al., 2025; Lin and Tsay, 2017; Sanagi et al., 2021).

The transition from vegetative growth to flowering is initiated at the shoot apical meristem and requires the integration of multiple endogenous and environmental signals. This developmental transition is accompanied by profound metabolic rearrangements and nutrient redistribution between source and sink tissues to ensure reproductive success, particularly under suboptimal growth conditions (Wingler, 2018). Flowering time is controlled by interconnected regulatory pathways involving photoperiod (Wang et al., 2024), temperature (Balasubramanian et al., 2006; Lee et al., 2025), vernalization (Huang et al., 2024), gibberellins (Zhang et al., 2023), hormonal balance (Campos-Rivero et al., 2017; Izawa, 2021; Martínez et al., 2004), sugar metabolism (Borghi, 2025), nutrient status (Gramma et al., 2025; Olas et al., 2019), and other stress-related signals. These pathways converge toward floral integrators such as *FLOWERING LOCUS T* (*FT*) and *SUPPRESSOR OF OVEREXPRESSION OF CONSTANS 1* (*SOC1*), which coordinate floral transition (Hepworth et al., 2002; Liu et al., 2009; Moon et al., 2005, 2003; Yoo et al., 2005). Although several regulatory networks controlling flowering have been characterized, the molecular connections linking nutrient status, metabolic homeostasis, and flowering regulation remain only partially understood (Cho et al., 2025).

While N fertilization is widely used to sustain agricultural productivity, excessive application of synthetic fertilizers has major environmental consequences, including greenhouse gas emissions and water ecosystem contamination (Bijay-Singh and Craswell, 2021; Menegat et al., 2022; Tyagi et al., 2022). Improving plant adaptation to reduced N availability while maintaining productivity therefore represents a major objective for sustainable agriculture. In this context, plant-associated beneficial microorganisms have emerged as promising strategies to enhance NUE and improve plant resilience against environmental stresses (Chen et al., 2020).

Among these microorganisms, the beneficial bacterium *Enterobacter* sp. SA187 has been shown to promote plant growth and improve tolerance to abiotic stresses, including heat and salinity (Andrés-Barrao et al., 2017; Shekhawat et al., 2021; Rolli et al., 2022; Rahman et al., 2025). Previous studies demonstrated that ethylene signalling is the central component of the beneficial interaction between SA187 and *Arabidopsis*. In several stress conditions, SA187-mediated benefits were abolished or strongly reduced in ethylene-insensitive mutants such as *ein2-1* and *ein3-1* (Zélicourt et al., 2018; Andrés-Barrao et al., 2021; Shekhawat et al., 2021). The involvement of ethylene signalling in SA187-mediated beneficial effects was recently extended to nitrogen limitation. Under low nitrate availability, SA187 promotes plant growth and nitrate accumulation and modulates the expression of high-affinity nitrate transporters, notably *NRT2*.*5* and *NRT2*.*6*. Importantly, the growth-promoting effect of SA187 under low nitrate is abolished in the ethylene-insensitive *ein2-1* mutant, and *NRT2*.*5* regulation occurs downstream of ethylene signalling, demonstrating that EIN2 dependent signalling is required for SA187-mediated beneficial effect under to low nitrate (Ilyas et al., 2026a), suggesting that this bacterium can also improve plant adaptation to N nutritional stress. However, the molecular and metabolic mechanisms underlying this beneficial interaction remain to be fully explored and elucidated.

Indeed, beyond transcriptional regulation, SA187 mediated growth promotion may also involve extensive remodelling of plant metabolism. Beneficial plant microbe interactions can alter the accumulation of key metabolites involved in stress responses, energy metabolism, and developmental regulation. For example, under salt stress, SA187 inoculation attenuated the stress-induced accumulation of abscisic acid (ABA) and jasmonic acid (JA), highlighting the ability of SA187 to modulate plant hormonal responses during stress adaptation (Zélicourt et al., 2018). Because plant metabolic composition is strongly influenced by nutrient availability, particularly N status, changes in amino acid metabolism, carbon metabolism, and hormone related pathways may represent important components of the SA187 induced response under N limitation.

To decipher the mechanisms through which beneficial microorganisms regulate plant responses, integrating multiple omics layers represents a powerful approach. Combining transcriptomic and metabolomic datasets enables the identification of molecular signatures associated with beneficial interactions and provides insights into the regulatory networks underlying complex phenotypes. Multi-omics approaches, such as DIABLO implemented in the mixOmics framework (Singh et al., 2019), enable the integration of heterogeneous datasets to identify correlated molecular signatures that discriminate biological conditions and may predict physiological responses.

Here, we investigated how SA187 inoculation affects *Arabidopsis thaliana* responses to low nitrate by combining metabolomic and transcriptomic approaches using the DIABLO framework implemented in mixOmics. Multi-omics integration identified molecular signatures associated with SA187 inoculation, including genes and metabolites linked to stress responses, hormonal regulation, and, flowering and reproductive development. Consistent with these molecular signatures, SA187 accelerated bolting and enhanced reproductive development under low nitrate availability. Interestingly, SA187 also promoted earlier bolting in the ethylene-insensitive *ein2-1* mutant, suggesting that, unlike previously described SA187 mediated growth promotion, its effect on reproductive transition is independent of ethylene signalling. Together, these results reveal that SA187 affects plant developmental timing under N limitation, accelerating flower development and connect metabolic and transcriptional reprogramming induced by SA187 with the transition to reproductive growth.

## Results

### GC-MS and HPLC-MS analysis revealed modifications of the whole plant metabolism in response to low nitrate conditions and bacterial inoculation

To analyse how SA187 inoculation reshapes plant metabolism under low nitrate conditions, metabolomic analyses were performed on plants 15 days after germination (DAG), using an experimental set up similar that was previously conducted in Ilyas et al., 2026a: briefly sterilized seeds were inoculated with SA187 or mock-treated and grown *in vitro* on modified ½ MS medium supplemented with either 20mM or 1mM KNO_3_. Root and shoot material were harvested 15 days after germination (DAG). GC-MS metabolic profiling and HPLC amino-acid analysis showed that SA187 inoculation altered the relative abundance of multiple metabolites in both shoot and root, including metabolites associated with carbon and nitrogen metabolism. These changes included organic acids, amino acids, and stress-associated metabolites. Importantly, these responses differed markedly between nitrate conditions, indicating that the metabolic response to SA187 is strongly dependent on nitrate availability (Fig. 1).

**Figure 1.**
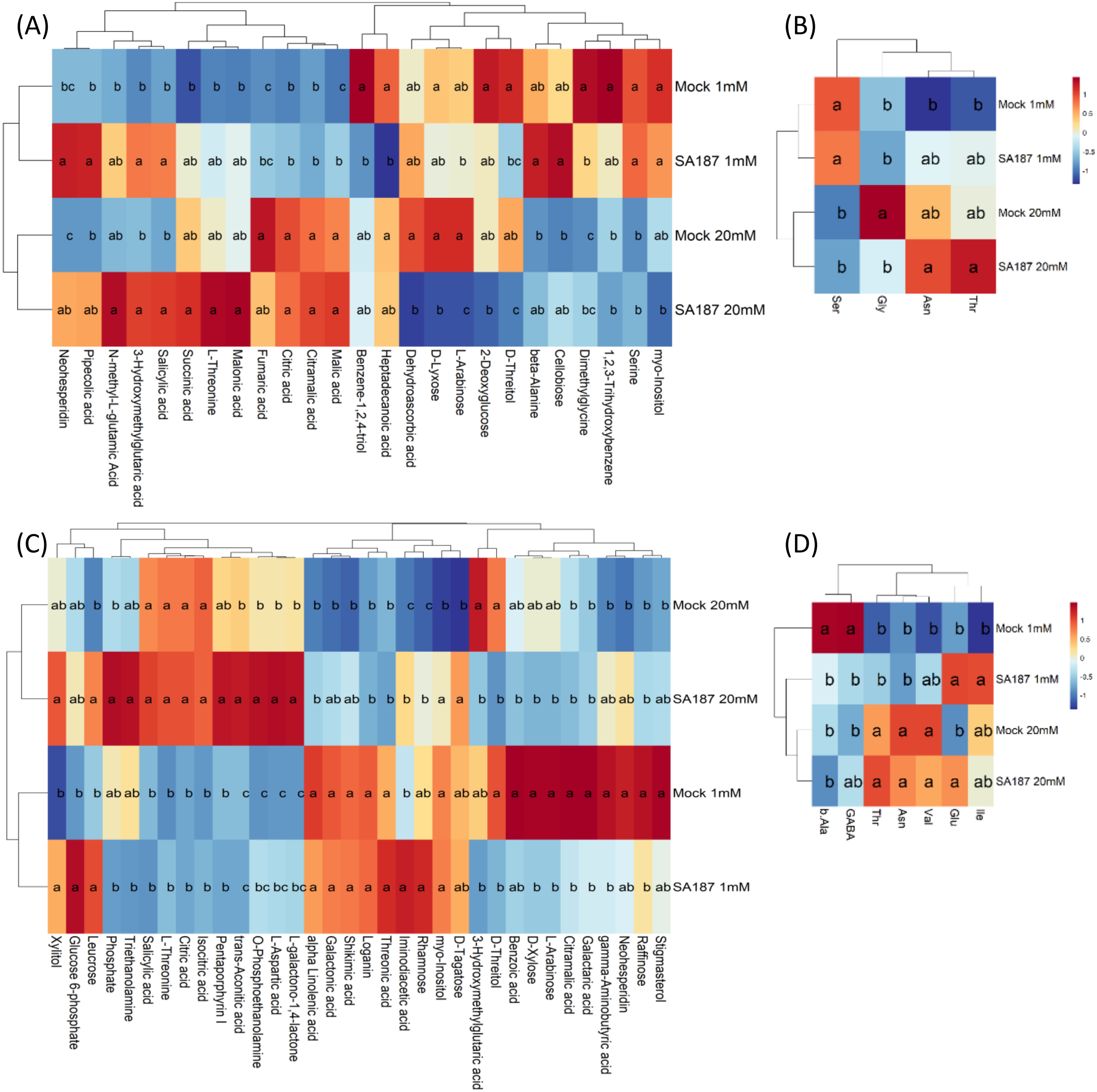
SA187 inoculation alters organ-specific metabolic changes depending on nitrogen availability. Metabolite and free amino acid profiles were analysed in shoots and roots of 16-day-old Arabidopsis thaliana plants grown under low (1 mM NO_3_^−^) or nitrogen-replete (20 mM NO_3_^−^) conditions and inoculated with Enterobacter sp. SA187 or mock-treated. (A, C) Heatmaps of metabolites analysed by GC–MS in shoots (A) and roots (C). (B, D) Heatmaps of free amino acids quantified by OPA-HPLC in shoots (B) and roots (D). GC-MS peak areas and OPA-HPLC amino acid concentrations were normalized as described in the Methods, and mean values for each experimental condition were subsequently standardized for each metabolite by z-score transformation for heatmap visualization. Only compounds showing at least one significant difference among the four experimental conditions are displayed. For each metabolite or amino acid, differences among conditions were assessed using a linear model with experimental group as the explanatory factor, followed by pairwise comparisons of estimated marginal means using the emmeans package. Different letters indicate significantly different groups (P < 0.05); groups sharing at least one letter are not significantly different. Heatmap values represent standardized group means. Data were obtained from three biological replicates per condition (n = 3).

In shoots, GC-MS profiling revealed both nitrate-independent and low-nitrate-specific metabolic responses to SA187 inoculation (Fig. 1A). Under low nitrate, SA187 significantly increased the relative abundance of malic acid, neohesperidin, pipecolic acid, N-methyl-L-glutamic acid, 3-hydroxymethylglutaric acid (3-HMG) and salicylic acid, while the relative abundance of D-threitol, dimethylglycine, heptadecanoic acid and benzene-1,2,4-triol decreased. Similar responses were observed under 20 mM nitrate: neohesperidin, 3-HMG, and salicylic acid increased, whereas D-threitol decreased , indicating that these responses to SA187 occurred at both nitrate level. In contrast, the changes in malic acid and pipecolic acid were specifically detected under low nitrate conditions. HPLC analysis revealed no significant effect of SA187 on the analysed shoot amino acids under low nitrate, whereas glycine was significantly decreased by SA187 under 20 mM nitrate (Fig. 1C).

In roots, GC-MS analysis revealed significant changes in several carbohydrate- and organic acid-related metabolites (Fig. 1B). Under low nitrate, SA187 increased xylitol, glucose-6-phosphate, leucrose and iminodiacetic acid in relative abundance, whereas D-threitol, D-xylose, arabinose, citramalic acid, galactaric acid, neohesperidin and raffinose decreased. Among these changes, increased leucrose and iminodiacetic acid levels were also observed under 20 mM nitrate, whereas several additional metabolites, including aspartic acid and phosphoethanolamine, were affected by SA187 only under nitrate-replete conditions. HPLC analysis further revealed a distinct response of the root amino acid pool under low nitrate (Fig. 1D). SA187 significantly increased glutamate and isoleucine levels, whereas GABA and β-alanine levels decreased. The SA187-associated increase in glutamate was observed at both nitrate levels. By contrast, the increase in isoleucine and the decreases in GABA and β-alanine were detected only under nitrate limitation. In contrast, threonine, asparagine and valine were significantly affected by SA187 only under 20mM KNO_3_ (Fig. 1B, D).

Together, these results indicate that SA187 induces organ-specific metabolic remodelling, with the low-nitrate response characterized by changes in organic acids and stress-associated metabolites in shoots and by pronounced alterations in carbohydrate- and amino-acid-related metabolites in roots.

### Multi-omics integration identifies a flowering-related transcriptional signature associated with SA187 inoculation

To identify molecular signatures specifically associated with SA187 inoculation, transcriptomic data, previously generated by Ilyas et al. (2026a), were integrated with the metabolomic datasets using the DIABLO framework implemented in the mixOmics package (Rohart et al., 2017; Singh et al., 2019).

For both shoots and roots, latent components were retained to discriminate the four experimental conditions (mock 20 mM, SA187 20 mM, mock 1 mM and SA187 1 mM). Visualization of individual sample scores along the first two latent components showed that component 1 predominantly separated samples according to nitrate availability, whereas component 2 primarily separated SA187-inoculated from Mock plants (Supplementary Fig. S1). Thus, component 1 mainly captured variation associated with nitrate nutrition, while component 2 captured variation associated with bacterial inoculation. Based on this separation, subsequent analyses focused on the molecular variables selected by component 2 to characterize the SA187-associated multi-omics signature. In shoots, the component 2, discriminating SA187-inoculated plants from mock-treated plants, comprised 476 variables, including 419 transcripts, 12 amino acids and 45 metabolites (Supplementary Table S1). In roots, component 2 included 382 variables, including 315 transcripts, 12 amino acids and 45 metabolites (Supplementary Table S1). Together, these variables constituted the multi-omics signature associated with SA187 inoculation (Fig. 2).

**Figure 2.**
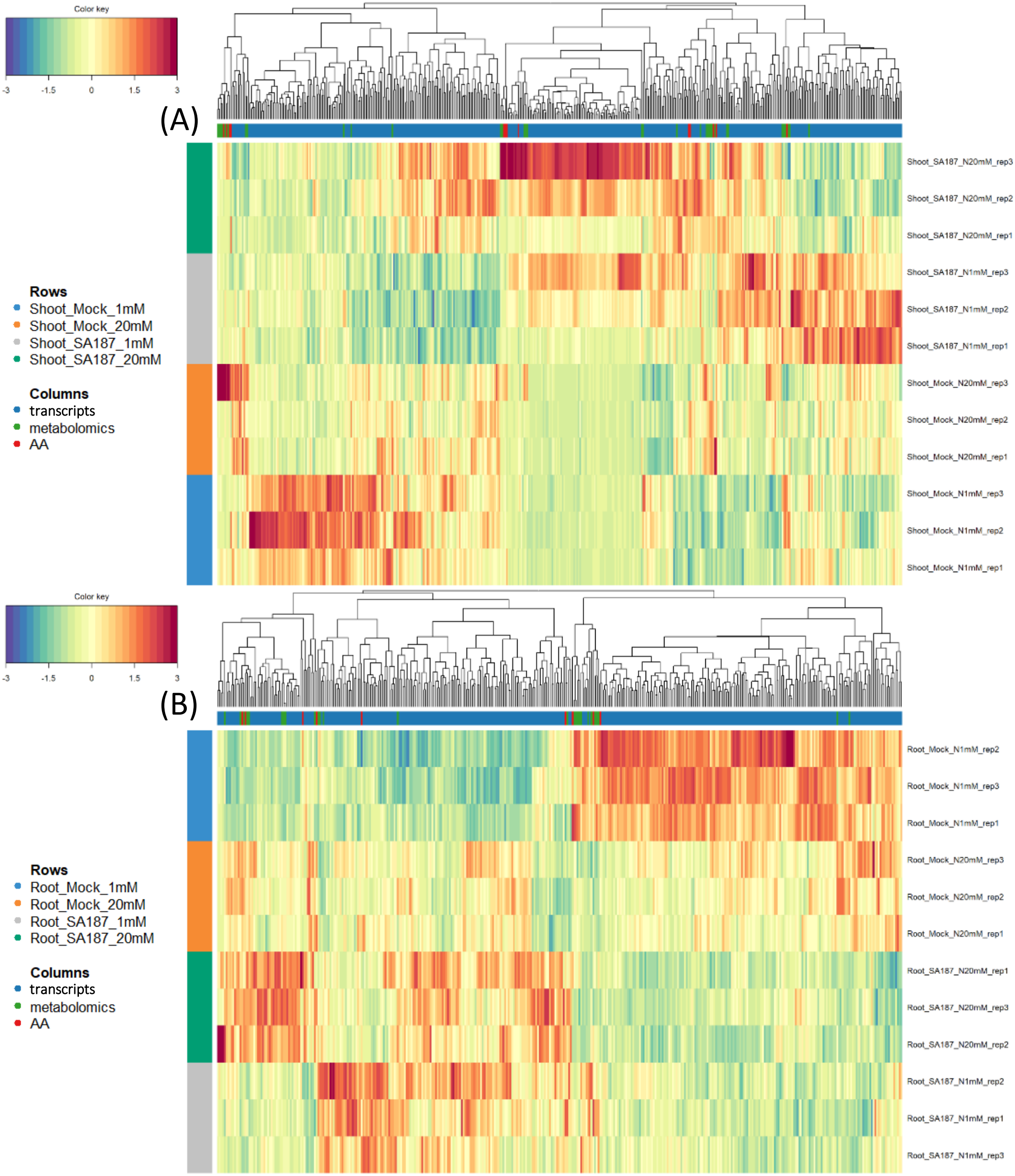
Multi-omics molecular signatures associated with SA187 inoculation identified by DIABLO. Clustered Image Maps (CIMs) showing the molecular variables selected by component 2 of the DIABLO multiblock sPLS-DA models for shoots (A) and roots (B). Component 2 was selected because it predominantly separated SA187-inoculated from Mock samples (Supplementary Fig. S1). Rows represent individual biological samples and columns represent molecular features selected from the integrated datasets. The column annotation identifies transcripts, GC-MS metabolites, and amino acids in blue, green, and red, respectively. Hierarchical clustering was performed using Euclidean distance and complete linkage. The heatmap colour scale represents the relative abundance/expression pattern of each selected molecular feature across samples. Each tissue dataset included three biological replicates per experimental condition (*n* = 3). Functional enrichment analysis of the transcripts selected on component 2 is presented in Supplementary Fig. S2, with complete enrichment results provided in Supplementary Tables S1 and S2 for shoots and roots, respectively.

To determine the biological processes represented by this SA187-associated signature, Gene Ontology (GO) enrichment analysis was performed on the transcripts selected by component 2. Several significantly enriched GO biological-process terms were related to phytohormone responses, consistent with previous evidence implicating for example ethylene signalling in SA187-mediated response (Ilyas et al., 2026a, 2026b). In shoots, enriched GO terms included “reproductive shoot system development” and “floral organ development”. Defence-associated terms, including “defence response”, “systemic acquired resistance”, and “response to salicylic acid”, were also enriched (Supplementary Fig. S2; Supplementary Table S2).

GO enrichment analysis of the root dataset identified fewer significantly enriched biological process terms (Supplementary Fig. S2, Supplementary Table S2). Nevertheless, genes associated with developmental and defence related functions, including *SOC1* and *SOBIR1*, contributed to the SA187 associated component. Overall, these results indicate organ-specific features of the transcriptional response to SA187, with reproductive-development-related processes prominently enriched in shoots.

### SA187 accelerates flowering and enhances reproductive trait under low nitrate conditions

Because multi-omics integration identified flowering as one of the biological processes most strongly associated with SA187 inoculation, it was next investigated in wild type and in the ethylene insensitive mutant *ein2-1* whether these molecular signatures translated into changes in plant development. The use of *ein2-1* was motivated by the established involvement of ethylene signalling in the beneficial interaction between SA187 and *Arabidopsis*. Previous studies showed that SA187-mediated stress tolerance requires functional ethylene signalling (Zélicourt et al., 2018; Shekhawat et al., 2021; Rolli et al., 2022; Ilyas et al., 2026a), and, under low nitrate, SA187-mediated growth promotion and regulation of specific high-affinity nitrate transporters were shown to depend on EIN2 (Ilyas et al., 2026a). Flowering time, assessed using bolting kinetics, showed that SA187 accelerated the transition from vegetative to reproductive growth. Kaplan-Meier survival analysis showed that inoculated plants initiated bolting significantly earlier than mock-treated plants (Fig. 3 A). Although the *ein2-1* mutant flowered later than Col-0 under all conditions, SA187 significantly accelerated flowering in both genotypes, indicating that the promotive effect of SA187 on flowering is at least partially independent of ethylene signalling.

**Figure 3.**
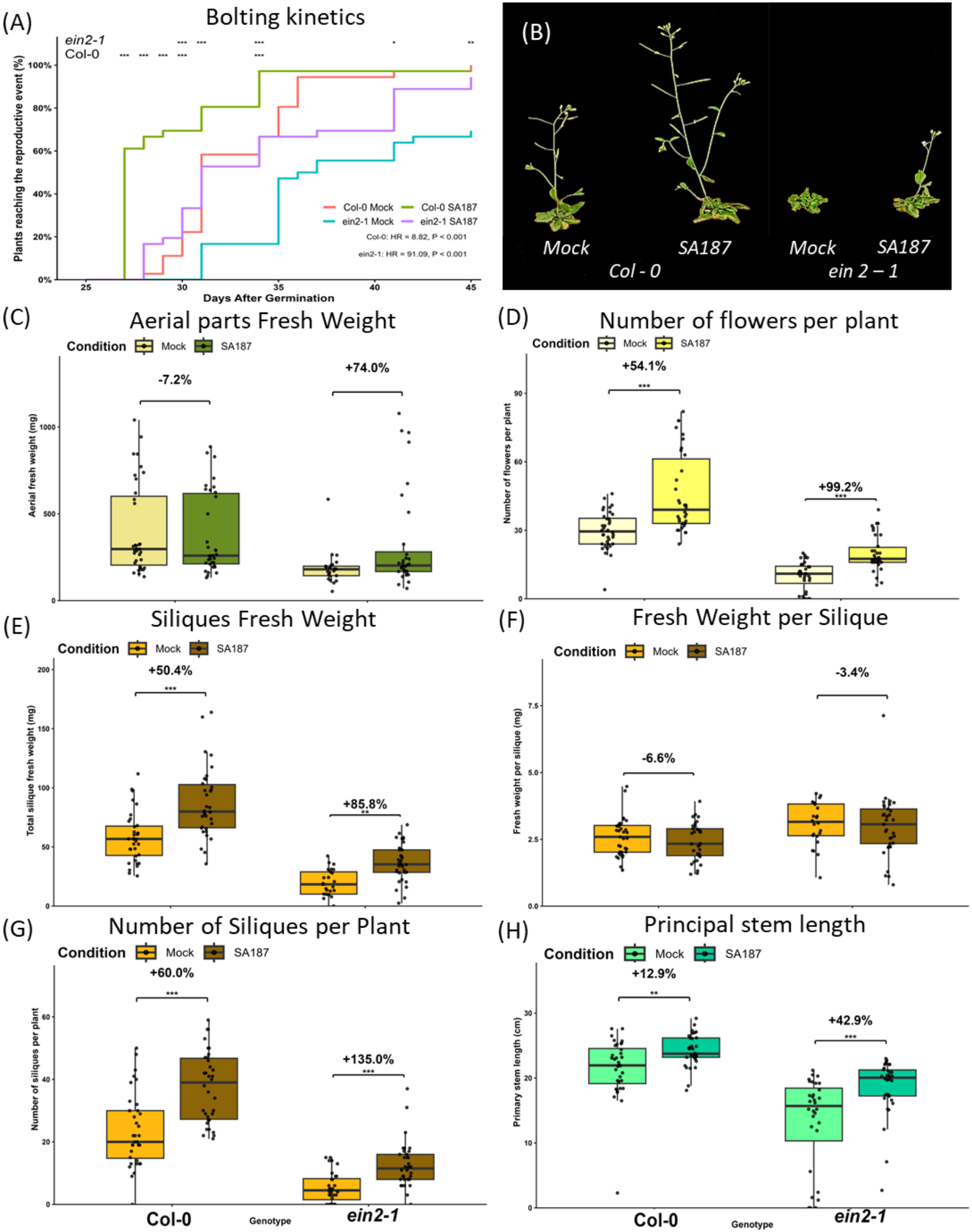
SA187 inoculation accelerates bolting and modifies reproductive traits under low nitrogen. Col-0 and ethylene-insensitive *ein2-1* plants were grown under low-nitrogen conditions (1 mM NO_3_^−^) with or without *Enterobacter* sp. SA187 inoculation and phenotyped until 45 days after germination (DAG). (A) Cumulative bolting curves from 25 to 45 DAG, expressed as the percentage of plants that had bolted at each observation time. (B) Representative plants at 45 DAG. Images are shown for qualitative comparison of plant architecture and are not presented to scale. (C) Aerial-part fresh weight, corresponding to leaves and stems (mg). (D) Root fresh weight (mg). (E) Total silique fresh weight per plant (mg). (F) Mean fresh weight per silique (mg). (G) Total number of siliques per plant. (H) Main stem length (cm). Data from three independent biological experiments were combined for the analysis, with approximately 12 plants per genotype and inoculation condition in each experiment. For panels C–H, boxes represent the interquartile range (IQR), with the horizontal line indicating the median. Whiskers extend to the most extreme values within 1.5×IQR from the lower and upper quartiles, and individual points represent individual plants. Percentages above each comparison indicate the relative change in the raw mean of SA187-inoculated plants compared with the corresponding Mock treatment within each genotype, calculated as ((SA187-Mock)/Mock)×100. Continuous traits were analysed using linear models including biological experiment as a blocking factor and genotype, inoculation and their interaction as explanatory variables. Count traits were analysed using negative-binomial generalized linear models with the same factorial structure. Mock and SA187 treatments were compared within each genotype using estimated marginal means, with *P*-values adjusted for the two within-genotype comparisons using the Holm method. Statistical significance is indicated as *P* < 0.05 *; *P < 0*.*01 **; and P < 0*.*001 \*\*\**

At 45 DAG, SA187 inoculation altered biomass allocation and reproductive performance (Fig. 3). Shoot and root fresh weights were not significantly affected in Col-0 plants, whereas biomass increased significantly in the *ein2-1* mutant (Fig. 3 C). In both genotypes, SA187 significantly increased stem length (Fig. 3 H), indicating enhanced reproductive growth. SA187 also promoted reproductive output by increasing the number of flowers and siliques, resulting in a higher total silique fresh weight (Fig. 3 D-F). As the fresh weight of individual siliques remained stable (Fig. 3 G), the increase in silique biomass mainly resulted from the production of a greater number of reproductive organs.

These results confirm the hypothesis raised by multi omics integration indicating that SA187 inoculation influence flowering time and development. They are also supporting that SA187 can increase plant performance under nitrogen scarcity even on a long-term basis, that was suggested during previous analysis.

### Most SA187-associated transcriptional responses persist in ein2-1 under low nitrate conditions

To further investigate the transcriptional signature identified by the multi-omics analysis and determine whether determine whether these responses require functional EIN2, selected candidate genes, associated with GO term linked with flowering such as “flower development” or “reproductive shoot system development”, were analysed by RT-qPCR in Col-0 and the ethylene-insensitive *ein2-1* mutant under low-nitrate conditions. The selected genes revealed distinct transcriptional responses to SA187 inoculation (Fig. 4). In Col-0, SA187 significantly reduced the expression of *BOP2, CGA1* and *COL1*, whereas it increased the expression of *FLP2, HAE, RGL1, SEP3* and *SOBIR1*. Among the genes selected by the

**Figure 4.**
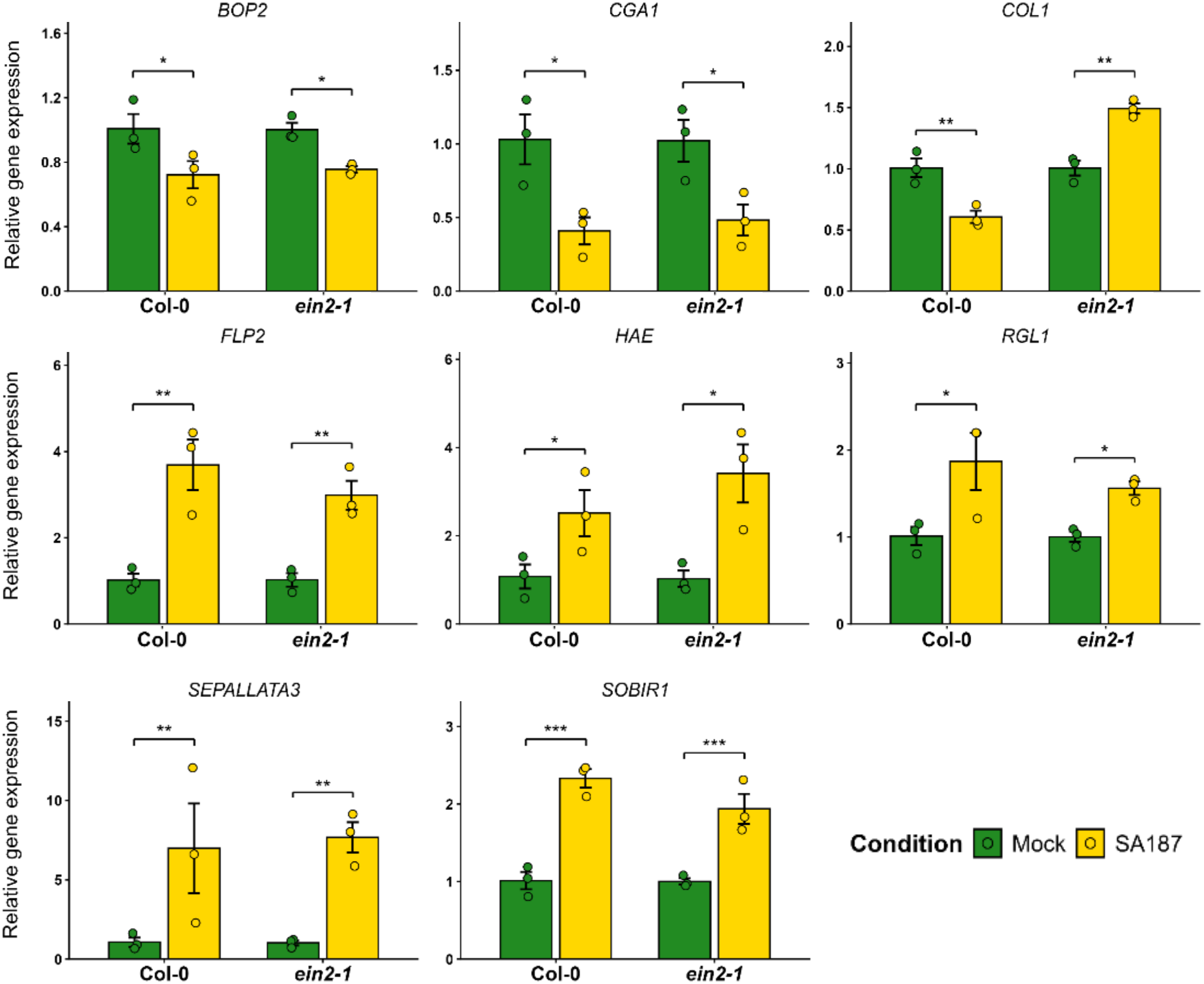
RT-qPCR analysis of SA187-responsive candidate genes in Col-0 and *ein2-1* under low nitrate conditions. Relative expression levels of *BOP2 (*AT2G41370*), CGA1 (*AT4G26150*), COL1 (*AT5G15850*), FLP2 (*AT5G10625*), HAE (*AT4G28490*), RGL1 (*AT1G66350*), SEPALLATA3 (*AT1G24260) and *SOBIR1* (AT2G31880) were determined in shoots of Col-0 and the ethylene-insensitive *ein2-1* mutant grown under low nitrate conditions and inoculated with SA187 or mock-treated. Candidate genes were selected based on the flowering-, development- and defence-related transcriptional signatures identified by the DIABLO multi-omics analysis. Gene expression was determined by RT-qPCR and is presented relative to the corresponding Mock condition. Mock-treated Col-0 and *ein2-1* samples were therefore normalized separately and should not be used to compare baseline expression between genotypes. Bars show mean ± SE, and points represent three independent biological replicates, each comprising pooled tissue from 4–6 plants. Statistical comparisons between Mock and SA187 treatments were performed separately within each genotype. Asterisks indicate significant differences between treatments. *P* < 0.05 *, *P* < 0.01 **, *P* < 0.001 ***

DIABLO model, *SEPALLATA3* (*SEP3*) encodes a MADS-box transcription factor with a central role in floral organ identity and morphogenesis through the formation of transcriptional complexes controlling floral development (Kaufmann et al., 2009). *CONSTANS-LIKE1* (*COL1*), a close homolog of the photoperiodic flowering regulator *CONSTANS*, is under circadian regulation, although its contribution to flowering-time regulation in *Arabidopsis* remains unclear (Ledger et al., 2001). The selected genes also included *HAESA* (*HAE*), a leucine-rich repeat receptor-like kinase required for the developmentally regulated abscission of floral organs (Jinn et al., 2000). Together, the selection of these genes is consistent with the GO enrichment analysis and indicates that the SA187-associated transcriptional signature encompasses multiple aspects of reproductive development.

In addition, the transcriptional signature associated with SA187 inoculation was not restricted to reproductive development. Component 2 also selected genes involved in defence- and nutrient-related processes, consistent with previously reported responses to SA187. And some selected genes can also be associated to defence related GO term. For example, *SUPPRESSOR OF BIR1-1* (*SOBIR1*) encodes a receptor-like kinase involved in immune signalling and defence responses (Gao et al., 2009; Liu et al., 2016), whereas *CYTOKININ-RESPONSIVE GATA FACTOR1* (*CGA1/GNL*) encodes a GATA transcription factor involved in chloroplast development and regulation of genes associated with nitrogen assimilation, including *GLU1/Fd-GOGAT* (Hudson et al., 2011; Chiang et al., 2012). Thus, the emergence of reproductive-development-related processes occurred within a broader SA187-associated transcriptional signature encompassing defence and nutrient-related responses.

Most SA187-associated expression responses were maintained in the *ein2-1* background: *BOP2* and *CGA1* remained downregulated by SA187, while *FLP2, HAE, RGL1, SEP3* and *SOBIR1* remained significantly induced. In contrast, *COL1* displayed an opposite response, with SA187 decreasing its expression in Col-0 but increasing its expression in *ein2-1*. Thus, disruption of EIN2 did not abolish the overall SA187-associated transcriptional signature but differentially affected the regulation of individual components, with the direction of the *COL1* response differing between genetic backgrounds.

Together, these results support the reproductive-development-related transcriptional signature identified by the multi-omics analysis and show that most of the tested expression responses persist in the absence of functional EIN2. These findings are consistent with the persistence of SA187-accelerated flowering, assessed by bolting time, in the *ein2-1* mutant.

## Discussion

Previous studies have established *Enterobacter* sp. SA187 as a beneficial bacterium capable of improving plant performance under adverse environmental conditions. SA187 was recently shown to promote *Arabidopsis* growth under low nitrate by increasing nitrate accumulation and shoot N allocation and by regulating high-affinity nitrate transporters, with the growth-promoting effect being abolished in the ethylene-insensitive *ein2-1* mutant (Ilyas et al., 2026a). This study focused on early vegetative growth and nutrient acquisition using transcriptomic analysis. To extend those findings, it was investigated whether SA187 alters plant metabolism under nitrate limitation and whether these changes are associated with reproductive development. Metabolomic profiling was therefore performed under the same experimental conditions as the available transcriptomic dataset to ensure a proper comparison of these datasets and to enable their integration.

Under low nitrate, SA187 remodelled plant metabolism in an organ-specific manner (Fig. 1). In shoots, SA187 increased the accumulation of 3-HMG, a metabolic intermediate connected to acetyl-CoA-derived pathway and the mevalonate pathway and lipids biosynthesis, linking its accumulation to broader changes in carbon and isoprenoid metabolism. Several metabolites associated with stress and signalling responses were also increased, including malic acid, the defence-related signalling phytohormone salicylic acid and the defence-associated metabolite pipecolic acid (Návarová et al., 2012), suggesting that SA187 inoculation has both primary but also on specialized metabolism and adaptation to stresses, a feature commonly observed and confirmed by previous transcriptomics analyses (Ilyas et al., 2026a, 2026b). Roots displayed pronounced changes in carbohydrate- and amino acid-related metabolites. Indeed, the sugar contents were altered by SA187 inoculation. For example, raffinose and xylose decreased in relative abundance, whereas glucose-6-phosphate and xylitol increased, that could reflect the metabolic readjustment that was observed in previous study leading to an overall global C content reduction. This might be also the case for N related metabolite such as, for example, amino acids. In particular, glutamate and isoleucine accumulated in SA187-inoculated roots while GABA and β-Alanine were reduced. Overall, these observations are consistent with an adjustment of central carbon and nitrogen metabolism, although metabolite relative abundance alone does not allow changes in metabolic fluxes or nitrogen remobilization to be inferred.

Interestingly, integration of the metabolomic and transcriptomic datasets further showed that the SA187-associated molecular signatures extended beyond pathways directly related to nutrient acquisition and stress responses. Component 1 from DIABLO predominantly discriminated samples according to nitrate availability, whereas component 2 predominantly separated SA187-inoculated from mock treated sample (Supplementary Fig. S1). GO enrichment of transcripts contributing to the latter component identified reproductive shoot system development and floral organ development among the significantly enriched biological processes in shoots (Supplementary Fig. S2).

Interestingly, consistent with this enrichment, under low nitrate conditions, SA187-inoculated plants bolted earlier than mock-treated plants (Fig. 3 A, B). At 45 DAG, they had produced longer stems and more flowers and therefor more siliques, which resulted in an increased total silique fresh weight (Fig. 3 D-G). Mean fresh weight per silique was not significantly affected, indicating that the increase in total silique fresh weight was associated with silique number rather than mean silique weight. Shoot fresh weights of Col-0 plants remained similar between treatments at this stage (Fig. 3 C). RT-qPCR analysis confirmed significant SA187-dependent changes in several genes acting at different stages of reproductive development, including, among others, the MADS-box transcription factor *SEP3*, required for floral meristem determinacy (Hugouvieux et al., 2018), the BTB-ankyrin transcriptional co-regulator *BOP2*, involved in floral meristem fate and organ abscission (Xu et al. 2010), and the IDA receptor *HAE*, necessary for floral organ abscission (Jinn et al., 2000; Kumpf et al., 2013) (Fig. 4; Supplementary Table S1). Rather than demonstrating that these genes directly control the SA187 phenotype, their coordinated selection indicates that transcriptional processes related to reproductive development form part of the molecular response associated with bacterial inoculation.

In *Arabidopsis*, flowering time exhibits a non-linear response to nitrate availability. Moderate nitrate limitation can promote earlier flowering, whereas both excessive N supply and severe N limitation can delay reproductive transition (Lin and Tsay, 2017). Nitrogen status is integrated with flowering regulatory networks through several mechanisms involving the circadian clock, photoperiodic signalling and central flowering regulators, illustrating that N functions not only as a nutrient but also as a developmental signal (Olas et al., 2019; Gramma et al., 2025). These findings demonstrate that nitrogen availability can influence the pathways controlling floral transition. SA187 modifies several nitrogen-associated traits, including shoot N allocation and the expression of high-affinity nitrate transporters under low nitrate (Ilyas et al., 2026a). An effect on flowering time is therefore not unexpected, although the mechanisms connecting nutrient-related responses with flowering remain unknown.

Interestingly, SA187 also accelerated bolting in *ein2-1*. Fresh weights were higher in SA187-inoculated *ein2-1* plants. Because many mock-treated *ein2-1* plants had not bolted by 45 DAG, the difference in aerial fresh weight may partly reflect the presence of inflorescence stems in a greater proportion of inoculated plants. The aerial fresh-weight difference should therefore not be interpreted as restored vegetative growth, which is lost in this mutant under low nitrate (Ilyas et al., 2026a). In *Arabidopsis*, SA187-induced salt tolerance relies on the activation of the plant ethylene signalling pathway (Zélicourt et al., 2018). Ethylene signalling has since emerged as a recurrent component of these beneficial effects, coordinating SA187-mediated acclimation under high-light stress (Shekhawat et al., 2024), elevated CO_2_ (Ilyas et al., 2026b) or heat (Shekhawat et al., 2021). Importantly, under the same low-nitrate context investigated here, the early vegetative growth-promoting effect of SA187 was abolished in the ethylene-insensitive *ein2-1* mutant, demonstrating an essential role for EIN2 in this response (Ilyas et al., 2026a). However, SA187 accelerated bolting not only in Col-0 but also in *ein2-1* plants (Fig. 3). Thus, unlike the previously described SA187-mediated promotion of vegetative growth under low nitrate, the acceleration of reproductive transition was maintained in the absence of functional EIN2.

The gene expression data further support this observation. Most tested candidate genes retained a significant response to SA187 in *ein2-1*: *BOP2* and *CGA1* remained downregulated whereas *FLP2, HAE, RGL1, SEP3* and *SOBIR1* remained induced (Fig. 4). In contrast, *COL1* displayed an opposite response to SA187 between Col-0 and *ein2-1*, indicating that this circadian-regulated CONSTANS homolog may therefore be influenced by EIN2 status. Together, these results indicate that disruption of EIN2 does not globally abolish the flowering-related transcriptional response to SA187 but might still alter the regulation of specific components. This provides, to our knowledge, the first evidence that a SA187-associated developmental response can be maintained in the *ein2-1* background and suggests that different SA187-mediated responses differ in their dependence on EIN2.

Salicylic acid increased in relative abundance in SA187-inoculated shoots. Its accumulation in shoots was not reported in the original characterization of the SA187-*Arabidopsis* interaction under salt stress (Zélicourt et al., 2018), where the hormonal response to the bacterium was dominated by a reduction in abscisic acid and jasmonic acid. However, this metabolic response is supported by a number of transcriptomic evidence. Indeed, GO terms related to salicylic acid responses were enriched among the transcripts selected as part of the SA187-associated signature in the present dataset, but also across previous studies of this interaction under salt, high-light, heat and elevated CO2 (Zélicourt et al., 2018; Andrés-Barrao et al., 2021; Shekhawat et al., 2021; Rolli et al., 2022; Ilyas et al., 2026a, 2026b). Association with salicylic-acid-related processes therefore appears to be a recurrent feature of response to SA187, across conditions and experimental designs. It therefore seems possible that plants would defend more promptly to pathogens and biotic stress resistance should also be tested in these conditions. Moreover, salicylic acid has also been implicated in flowering-time regulation (Martínez et al., 2004), raising the possibility that the bacterium might influence floral transition through salicylic acid signalling. In this context, SA187 may also modify how plants perceive or respond to their nutritional status. SA187 has previously been shown to increase nitrate accumulation and shoot N allocation under low nitrate (Ilyas et al., 2026a), while the present study identifies metabolic remodelling together with flowering-related transcriptional changes and earlier bolting. One possibility is therefore that SA187 alters the integration of nutritional, metabolic and developmental signals under low nitrate availability, shifting the balance towards reproductive transition. The genetic data indicate that SA187-mediated vegetative growth promotion and accelerated bolting differ in their dependence on EIN2. Vegetative growth promotion under low nitrate requires EIN2, whereas the acceleration of bolting does not. These responses may involve distinct signalling mechanisms operating in parallel or sequentially. Salicylic acid is one candidate, although other hormonal pathways, including gibberellin signalling, may also contribute (Izawa, 2021). Establishing the causal relationships between these processes will require direct functional analysis of the candidate pathways identified here.

From an agronomic perspective, the ability of beneficial microorganisms to modify reproductive timing under reduced N availability may be relevant for low-input cropping systems, although whether earlier flowering is advantageous will depend on crop species, environmental conditions and the consequences of altered flowering time, final fruit or seed yield. Beneficial effects of SA187 have previously been reported in crop species such as wheat (Zélicourt et al., 2018; Shekhawat et al., 2021) and tomato (Rahman et al., 2025). Future studies should determine whether SA187 similarly affects flowering time and final seed or fruit yield in crops.

Overall, our results extend the known effects of SA187 under low nitrate from vegetative growth and nitrate acquisition to reproductive development. Integrating transcriptomic and metabolomic datasets identified reproductive-development-related processes within SA187-associated molecular response, revealing a flowering-related transcriptional signature that was further supported by targeted expression analysis. Consistent with this molecular signature, phenotypic analyses showed that SA187 accelerates bolting and increases silique number and total silique fresh weight. Most importantly, the persistence of accelerated bolting in *ein2-1* distinguishes this developmental response from previously characterized SA187-mediated beneficial effects that require EIN2 dependent ethylene signalling, suggesting that distinct SA187-mediated responses differ in their dependence on EIN2. Interestingly, salicylic acid increased in relative abundance in SA187-inoculated shoots under low nitrate, while the SA187 associated transcriptional signature was enriched in genes involved in response to salicylic acid and systemic acquired resistance. This convergence between metabolomic and transcriptomic responses supports salicylic acid signalling as a candidate pathway that may contribute to the developmental response to SA187, although its functional involvement remains to be established. Future functional analyses of the flowering associated candidates identified here, together with investigation of salicylic acid signalling and measurements of final seed yield, seed quality, and reproductive fitness, will be required to determine the mechanisms linking SA187-mediated metabolic and transcriptional remodelling to reproductive transition under nitrate limitation.

## Materials & Methods

### Plant material and bacterial strain

The *Arabidopsis thaliana* Columbia accession (Col-0) and the ethylene-insensitive mutant *ein2-1* in the Col-0 genetic background (Guzmán and Ecker, 1990) were used in this study. The rifampicin and ampicillin resistant strain *Enterobacter* sp. SA187 tagged with GFP (SA187-GFP) was used for all inoculation experiments to allow bacterial tracking and ensure consistency with previous studies (Ilyas et al., 2026a, 2026b).

### Plant growth conditions and bacterial inoculation

*Arabidopsis thaliana* seeds were surface sterilized and inoculated with SA187 following the protocol previously described by Saad et al. (2018), with the same minor modifications as in Ilyas et al., 2026a. For bacterial inoculation, SA187-GFP was grown in liquid LB medium until exponential growth phase. For inoculated treatments (+SA187), bacteria were directly incorporated into the medium before plate pouring at a final concentration of 2 × 10^5^ cells mL^−1^. For mock-inoculated controls (Mock), an equivalent volume of sterile LB medium was added. Seeds were germinated *in vitro* on modified half-strength Murashige and Skoog medium (½MS) prepared using nitrogen-free MS basal salts (Apollo Scientific, Catalogue No. PMM531B). The medium was supplemented with 0.5 g L^−1^ MES buffer (pH adjusted to 5.8) and solidified with 9 g L^−1^ agar.

Two nitrate fertilization level conditions were established by supplementation with potassium nitrate (KNO_3_): low nitrate condition (1 mM KNO_3_) and nitrate replete condition (20 mM KNO_3_). To maintain equivalent added potassium concentrations between nitrate treatments, potassium chloride (KCl) was added from a 2 M stock solution to compensate for differences in K^+^ supplied by KNO_3_. The final concentration of added potassium (KNO_3_ + KCl) was adjusted to 20 mM in all media.

Following sowing, plates were stratified for 24 h at 4°C in darkness to synchronize germination. Plates were subsequently transferred vertically to controlled growth chamber conditions with a 16 h light/8 h dark photoperiod, day/night temperature of 20/18°C, light intensity of 120 µmol photons m^−2^ s^−1^, and relative humidity of 50 ± 10%. For gene expression analyses (RT-qPCR, RNAseq) and metabolomic analyses (HPLC, GC-MS), 6 days old seedlings were transferred onto fresh modified ½MS agar plate and let to grow until 15 DAG.

### Plant phenotyping and developmental analysis

At 10 days after germination (DAG), in vitro grown seedlings were transferred into pots containing a sterile perlite-sand mixture (3:1, v/v) and grown until 45 DAG. Plants were watered once per week with modified ½MS nutrient solution containing the 1mM nitrate (1 L solution per 24 plants in a shared tray).

Plant growth and developmental progression were monitored throughout the experiment. Phenotyping was performed in three independent biological experiments. In each experiment, 10-12 individual plants were analysed for each genotype and inoculation combination. Individual plants were treated as individual measurements, and experimental replicate was included as a blocking factor in the statistical analyses. The flowering transition was evaluated by recording bolting time, defined as the first visible emergence of the floral stem. At the reproductive stage (45 DAG), several developmental and physiological parameters were measured, including: flowering time kinetics, stem length, number of stem ramifications, number of flowers, number of siliques, shoot fresh weight, stem fresh weight, root fresh weight, total silique fresh weight. Flower number was defined as the number of flowers that was transformed into siliques (silique number) and the remaining flowers on the stem at 45 DAG.

### RNA extraction and quantitative RT-PCR analysis

Shoot and root tissues were collected from 15 days old Col-0 and *ein2-1* plants grown under mock- or SA187-inoculated conditions with 1 mM nitrate supply. For each condition, three independent biological replicates were collected, each consisting of pooled shoot tissues from 4-6 individual plants. Samples were immediately frozen in liquid nitrogen and stored at -80°C until RNA extraction. Total RNA was extracted using the Quick-RNA Miniprep Kit (R1055, Zymo Research, Irvine, CA, USA) according to the manufacturer’s instructions. RNA quantity and purity were assessed before reverse transcription using Nanodrop spectrophotometer. Complementary DNA (cDNA) synthesis was performed using the ImProm-II™ Reverse Transcription System (Promega) with oligo(dT) primers according to the supplier’s recommendations. Quantitative real-time PCR (RT-qPCR) was performed using SYBR Green I Master Mix (Roche) on a Bio-Rad CFX384 Real-Time PCR Detection System. One independent RNA extraction was performed per biological replicate. Two independent reverse-transcription reactions were performed from each RNA sample, and each resulting cDNA was analysed using three technical qPCR replicates. Gene expression levels were normalized using *ACTIN2* and *YSL8* reference genes and primer sequences can be found in supplemental table 3. Relative expression levels were calculated using the comparative ΔΔCt method (Livak and Schmittgen, 2001).

### Metabolomic profiling Extraction of metabolites

All extraction procedures were performed in 2 mL SafeLock Eppendorf tubes. Freeze-dried plant material was extracted using a constant ratio of 5 mg dry weight per 1 mL of extraction solvent, with the solvent volume adjusted proportionally when less plant material was available. The extraction solvent consisted of ice-cold water:acetonitrile:isopropanol (2:3:3, v/v/v) containing ribitol (4 mg L^−1^) as an internal standard. Samples were ground for 2 min using a ball mill and subsequently incubated for 10 min at 4°C under continuous shaking (1,500 rpm) using an Eppendorf Thermomixer. Cell debris was removed by centrifugation at 16,000 g for 10 min. For GC-MS analysis, 150 µL aliquots of the supernatant were transferred into fresh tubes, dried for 4 h at 35°C using a SpeedVac concentrator, and stored at -70°C until derivatization. One extraction blank was processed alongside the samples using the same protocol.

### GC-MS analysis

Sample derivatization and GC-MS analyses were performed according to Fiehn (Fiehn, 2006; Fiehn et al., 2008), using the Agilent Fiehn GC/MS Metabolomics RTL Library protocol (Agilent Technologies, Publication 5989-8310EN).

Prior to derivatization, samples were equilibrated at room temperature for 15 min before the tubes were opened and dried again for 2 h at 35°C. Dried extracts were resuspended in 10 µL of methoxyamine hydrochloride (20 mg mL^−1^ in pyridine) and incubated for 90 min at 30°C under continuous shaking. Subsequently, 90 µL of N-methyl-N-(trimethylsilyl)trifluoroacetamide (MSTFA; Regis Technologies) was added, and samples were incubated for an additional 30 min at 37°C. After cooling to room temperature, 90 µL of each derivatized extract was transferred into Agilent autosampler vials.

Samples were analysed 4 h after derivatization using an Agilent 7890B gas chromatograph coupled to an Agilent 5977A quadrupole mass spectrometer. One microlitre of each sample was injected in splitless mode. To avoid detector saturation for highly abundant metabolites, an additional injection was systematically performed at a split ratio of 1:30.

Chromatographic separation was carried out on a ZORBAX DB5-MS capillary column (30 m × 0.25 mm × 0.25 µm) equipped with a 10 m integrated guard column (Agilent Technologies). The oven temperature programme started at 60°C for 1 min, followed by a ramp of 10°C min^−1^ to 325°C and a final hold for 10 min. Helium was used as the carrier gas at a constant flow rate of 1.1 mL min^−1^. Injector, transfer-line, ion-source and quadrupole temperatures were maintained at 250°C, 290°C, 230°C and 150°C, respectively. After a solvent delay of 5.9 min, mass spectra were acquired over an m/z range of 50–600. Sample injection order was randomized. A mixture of fatty acid methyl esters (FAMEs; C8–C30) was analysed at regular intervals throughout the sequence to calibrate retention indices.

### Data processing

Raw Agilent GC-MS data were processed using AMDIS software (National Institute of Standards and Technology, NIST). Metabolites were identified by comparison with the Agilent Fiehn GC/MS Metabolomics RTL Library (version June 2008), containing retention indices and electron impact spectra for approximately 700 metabolites. Peak integration was performed using Agilent MassHunter Quantitative Analysis software for both splitless and split (1:30) acquisitions. All automatically integrated peaks were manually inspected and corrected when necessary to ensure accurate quantification. Normalized peak aeras were expressed in arbitrary units and represent semi-quantitative relative abundance.

### Amino acid quantification by OPA-HPLC

Amino acid extraction was performed using the same extraction procedure described above. Briefly, a 200 µL aliquot of the metabolite extract was transferred into a new tube and dried using a SpeedVac concentrator for 2 h at 30°C before resuspension in 1.3 mL of Milli-Q water. The o-phthaldialdehyde (OPA) derivatization reagent was freshly prepared every 48 h by dissolving OPA (12 mg mL^−1^) in 200 µL of methanol, followed by the addition of 1.8 mL of 0.5 M sodium borate buffer (pH 9.5) and 40 µL of 2-mercaptoethanol. The solution was filtered into an autosampler vial and used for a maximum of three days. Pre-column derivatization was performed automatically by mixing 10 µL of sample with 10 µL of OPA reagent in the injection loop, followed by a 2-min reaction period before injection.

Amino acids were separated using an Agilent 1260 Infinity HPLC system equipped with a fluorescence detector (Agilent G1321A). Fluorescence detection was performed at excitation and emission wavelengths of 340 and 455 nm, respectively. Chromatographic separation was carried out on a Symmetry C18 column (3.5 µm, 4.6 × 150 mm) maintained at 40°C. Elution was achieved using a gradient of buffer A (20% methanol, 80% sodium acetate, 1% tetrahydrofuran, pH 5.9) and buffer B (80% methanol, 20% sodium acetate, pH 5.9) at a constant flow rate of 0.7 mL min^−1^. The total run time was 42 min per sample. Chromatograms were processed using ChemStation software. Amino acid identities were confirmed by co-elution with authentic standards, and concentrations were determined using external calibration curves generated from analytical standards.

### RNA sequencing analysis

Transcriptomic datasets generated previously from shoots and roots of Mock- and SA187-inoculated Arabidopsis plants grown under 1- or 20mM nitrate were obtained from Ilyas et al. (2026a). RNA-seq data from the four experimental conditions (Mock 1 mM, SA187 1 mM, Mock 20 mM and SA187 20 mM) were used in the present study for integration with the metabolomic datasets generated under the same experimental conditions. Details regarding RNA extraction, library preparation, sequencing and primary transcriptomic analyses are provided in Ilyas et al. (2026a).

### Statistical analysis

All statistical analyses were performed in R version 4.6.0 (R Core Team, 2026) using RStudio 2026.01.1+403. Phenotyping experiments were conducted in three independent biological experiments, with 10-12 individual plants analysed per genotype × inoculation combination in each experiment. For continuous phenotypic traits, data were analysed using linear models including biological replicate as a blocking factor and genotype, SA187 inoculation and their interaction as explanatory factors (trait ∼ replicate + genotype × inoculation). Model assumptions were evaluated by inspection of residual and quantile–quantile plots and by assessing homogeneity of residual variance.

Count variables, including flower number, silique number, were analysed using generalized linear models with a negative-binomial error distribution, including biological replicate, genotype, inoculation and the genotype × inoculation interaction. For each trait, Mock and SA187 treatments were compared within each genotype using estimated marginal means calculated with the emmeans package. Within each trait, the two genotype-specific contrasts were adjusted for multiple testing using the Holm method. Statistical significance was considered at adjusted P < 0.05.

Bolting kinetics were analysed using a time-to-event framework, with emergence of the floral stem considered as the event of interest. Plants that had not bolted by the end of the experiment were treated as right-censored observations. Cumulative bolting curves were generated using the Kaplan-Meier estimator and are presented as the percentage of plants that had bolted over time. Cox proportional hazards models were used to evaluate the effects of genotype, SA187 inoculation and their interaction, with biological replicate included as a stratification factor. The effect of SA187 was additionally estimated separately within each genotype and reported as hazard ratios with 95% confidence intervals. To determine at which observed time points the cumulative proportion of bolted plants differed between Mock and SA187 treatments, complementary comparisons were performed within each genotype using Cochran-Mantel-Haenszel tests stratified by biological replicate, with Holm correction across tested time points.

For RT-qPCR analyses, statistical inference was based on three independent biological replicates per experimental condition. Each biological replicate consisted of pooled tissue from 4–6 plants and corresponded to one independent RNA extraction. Two independent reverse-transcription reactions were performed per RNA sample, and each resulting cDNA was analysed using three technical qPCR replicates. Technical replicates and reverse-transcription replicates were averaged to obtain one expression value per biological replicate. Statistical analyses were performed on ΔCt values using linear models including genotype, SA187 inoculation and their interaction. Pairwise Mock versus SA187 contrasts within each genotype were calculated from estimated marginal means. Relative expression values calculated using the ΔΔCt method were used for graphical representation. Statistical significance was set at P < 0.05.

### Multi-omics integration using DIABLO

Transcriptomic and metabolomic datasets were integrated separately for shoots and roots using the DIABLO (Data Integration Analysis for Biomarker discovery using Latent cOmponents) framework implemented in the mixOmics R package version 6.28.0 (Rohart et al., 2017; Singh et al., 2019). DIABLO was used to identify coordinated molecular signatures associated with SA187-mediated plant responses by integrating multiple omics layers measured under same biological conditions. Samples were classified according to the four experimental conditions (Mock 1 mM, SA187 1 mM, Mock 20 mM and SA187 20 mM nitrate). Prior to integration, RNA-seq data were normalized using the Trimmed Mean of M-values (TMM) method implemented in edgeR, while metabolomic datasets were normalized and scaled prior to analysis. DIABLO, based on sparse partial least-squares discriminant analysis (sPLS-DA), was used to identify correlated molecular features across omics layers that contributed to explain the outcome linked to the experimental conditions, meaning selecting variables that explain the most the differences, component 2 was selected identify genes, metabolite and AA that most explained the differences between mock- and SA187-inoculated samples.

### Gene Ontology enrichment analysis

Functional enrichment analysis was performed separately for shoots and roots using g:Profiler (Kolberg et al., 2023). Transcripts selected on DIABLO component 2 were used as input gene lists, and Arabidopsis thaliana was specified as the reference organism. Gene Ontology enrichment was assessed across the Biological Process (GO:BP), Molecular Function (GO:MF) and Cellular Component (GO:CC) domains. Additional functional annotation sources available through g:Profiler were also queried. Statistical significance was determined using the g:SCS multiple-testing correction implemented in g:Profiler, with an FDR adjusted P-value threshold of 0.05. Significantly enriched terms were subsequently examined to identify biological processes represented among transcripts selected by the SA187-associated component. Complete enrichment results are provided in Supplementary Tables S1 and S2.

## Supporting information

Supplementary_Table_S1_CIM_component2_SA187

Supplementary_Table_S2_GO_enrichement_analysis

Supplementary_Table_S3_qRT-PCR_Primer_sets

## Acknowledgments and funding statement

Bérengère Decouard was supported by funding from the Indo-French Centre for the Promotion of Advanced Research (IFCPAR/CEFIPRA) under project 68T06-1, and Amina Ilyas was supported by a PhD scholarship from the French Ministry of Higher Education and Research (Ministère de l’Enseignement supérieur et de la Recherche). This work was supported by funding from the Indo-French Centre for the Promotion of Advanced Research (IFCPAR/CEFIPRA) under project 68T06-1 and Saclay Plant Sciences (ANR-17-EUR-0007).

## Author Contributions

A.I and B.D. raised the hypothesis. B.D. and A.Z. designed experiments, analyzed data and interpreted results. B.D. did omics analyses and integration, phenotyping and gene expression experiments. A.I. generated metabolomic samples and C.M. performed metabolomic experiments. A.Z. supervised the project, and secured funding. B.D. prepared the figures. B.D. and A.Z. wrote the manuscript and all authors participated in manuscript revisions.

## Data Availability

The RNA-seq datasets used in this study are publicly available in the NCBI Gene Expression Omnibus (GEO) under accession number GSE300561 (https://www.ncbi.nlm.nih.gov/geo/query/acc.cgi?acc=GSE300561). In addition, the data are available in the CATdb database under the project name 2023_15_QS_SA187 (https://catdb.ips2.universite-paris-saclay.fr/ficheexperiment.html?experiment=706).

---

**Supplementary Figure S1. Sample distribution along the first two latent components of the DIABLO multi-omics analysis**. Individual sample scores are shown for shoots (A) and roots (B) across the four experimental conditions (Mock 1 mM, SA187 1 mM, Mock 20 mM, and SA187 20 mM nitrate). Samples were projected onto the first two latent components of the final multiblock sPLS-DA model integrating transcriptomic, metabolomic, and amino acid datasets. Ellipses indicate the distribution of samples within each experimental condition. Component 1 predominantly separated samples according to nitrate availability, whereas component 2 predominantly separated samples according to SA187 inoculation. Based on this pattern, molecular variables selected on component 2 were subsequently examined to characterize the multi-omics signature associated with SA187 inoculation.

**Supplementary Figure S2. Gene Ontology enrichment analysis of transcripts contributing to the SA187-associated multi-omics signature in shoots (A) and roots (B)**. Gene Ontology (GO) enrichment analysis was performed using g:Profiler on transcripts selected from DIABLO component 2, which predominantly discriminated Mock- and SA187-inoculated plants. The Manhattan plots display significantly enriched functional terms grouped according to annotation source. The y-axis represents the -log10 of the g:SCS-adjusted *P-*value. Circle colour indicates the annotation source (GO:MF in red, GO:BP in orange, GO:CC in green, KEGG in pink, and miRNA in blue), whereas circle size is proportional to the total number of genes annotated to each functional term. Selected significantly enriched GO biological process (GO:BP) terms were highlighted and numbered to facilitate their visualization, with the corresponding terms and adjusted *P*-values reported in the tables below each plot. In shoots (A), selected processes include reproductive shoot system development and floral organ development, together with processes associated with defence, responses to stimuli, and interspecies interactions. In roots (B), selected processes include oxoacid, glutathione, sulphur compound, and carboxylic acid metabolic processes, as well as responses to chemicals and oxygen levels and interspecies interactions. Complete GO enrichment results are provided in Supplementary Tables S2.

