## Supplementary_figure_S1_and_S2 for "*Enterobacter* sp. SA187 induces early flowering time on *Arabidopsis thaliana* under low nitrate conditions"

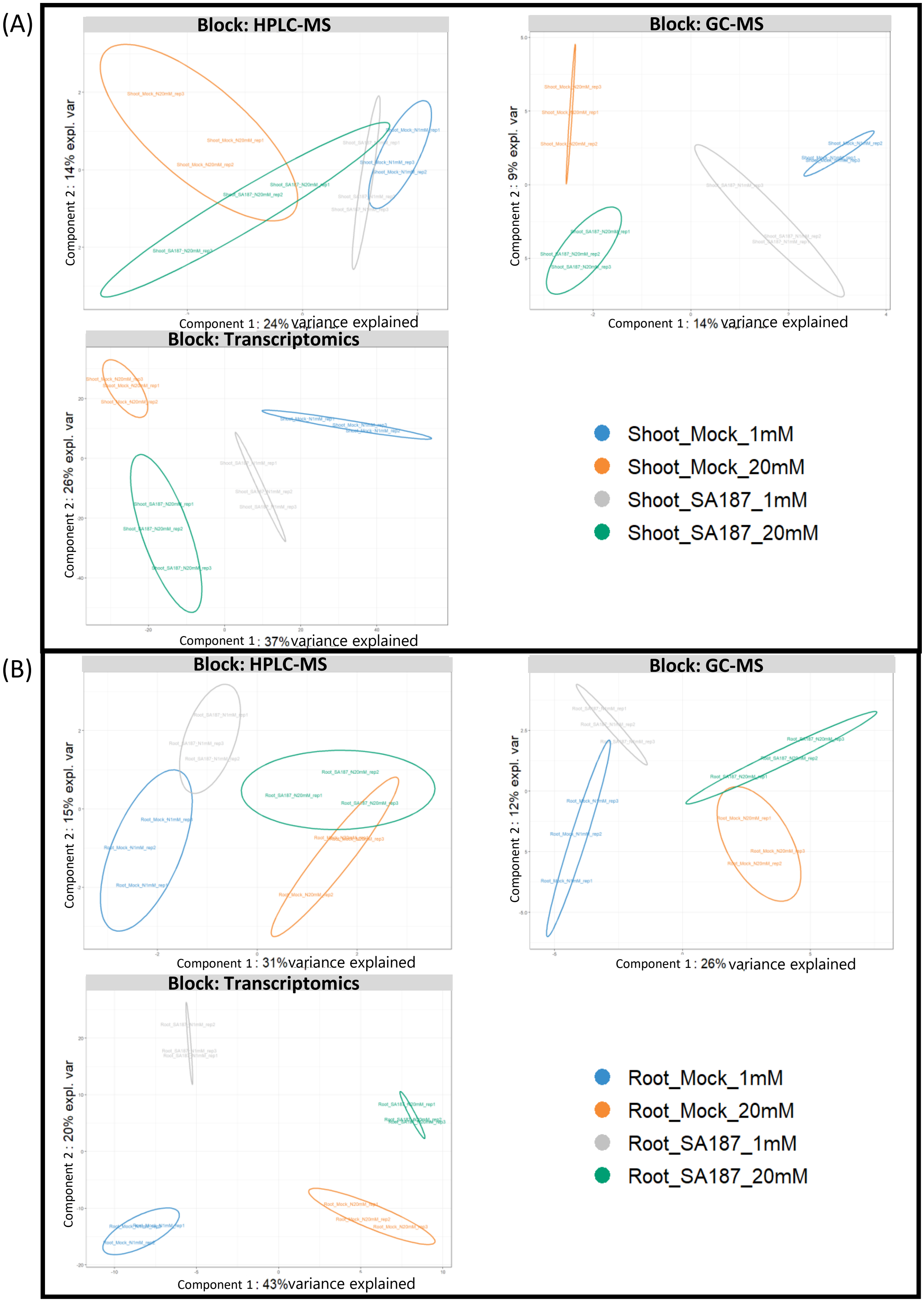


**Supplementary Figure S1. Sample distribution along the first two latent components of the DIABLO multi-omics analysis.** Individual sample scores are shown for shoots (A) and roots (B) across the four experimental conditions (Mock 1 mM, SA187 1 mM, Mock 20 mM, and SA187 20 mM nitrate). Samples were projected onto the first two latent components of the final multiblock sPLS-DA model integrating transcriptomic, metabolomic, and amino acid datasets. Ellipses indicate the distribution of samples within each experimental condition. Component 1 predominantly separated samples according to nitrate availability, whereas component 2 predominantly separated samples according to SA187 inoculation. Based on this pattern, molecular variables selected on component 2 were subsequently examined to characterize the multi-omics signature associated with SA187 inoculation.

(A)

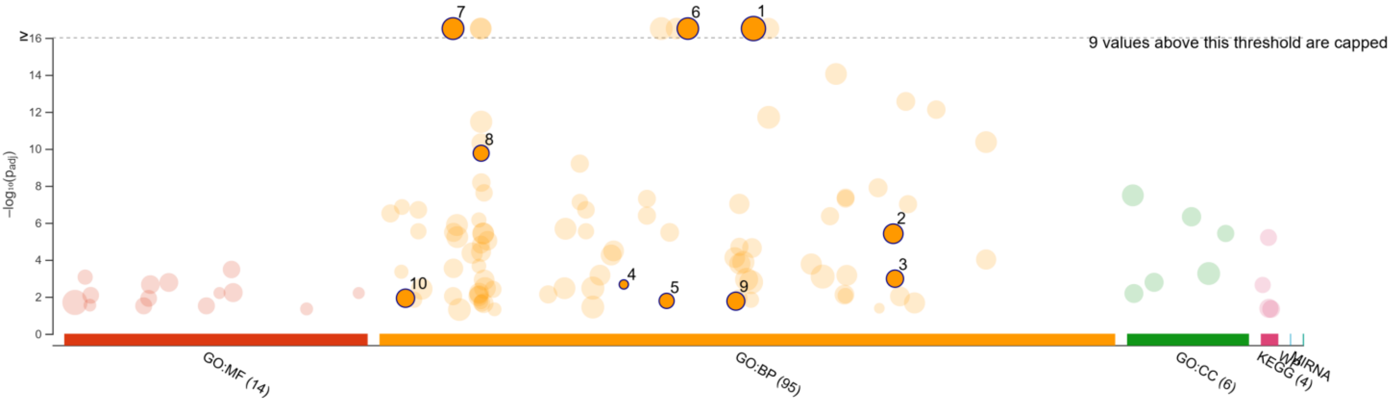



| ID | Source | Term ID | Term Name | $p_{adj}$ (query_1) |
|---|---|---|---|---|
| 1 | GO:BP | GO:0050896 | response to stimulus | $2.048×10^{-37}$ |
| 2 | GO:BP | GO:0090567 | reproductive shoot system development | $3.911×10^{-6}$ |
| 3 | GO:BP | GO:0090693 | plant organ senescence | $1.055×10^{-3}$ |
| 4 | GO:BP | GO:0034758 | positive regulation of iron ion transport | $2.163×10^{-3}$ |
| 5 | GO:BP | GO:0042542 | response to hydrogen peroxide | $1.672×10^{-2}$ |
| 6 | GO:BP | GO:0044419 | biological process involved in interspecies interaction between organisms | $8.073×10^{-29}$ |
| 7 | GO:BP | GO:0006952 | defense response | $2.193×10^{-28}$ |
| 8 | GO:BP | GO:0009627 | systemic acquired resistance | $1.735×10^{-10}$ |
| 9 | GO:BP | GO:0048437 | floral organ development | $1.738×10^{-2}$ |
| 10 | GO:BP | GO:0002376 | immune system process | $1.200×10^{-2}$ |

(B)

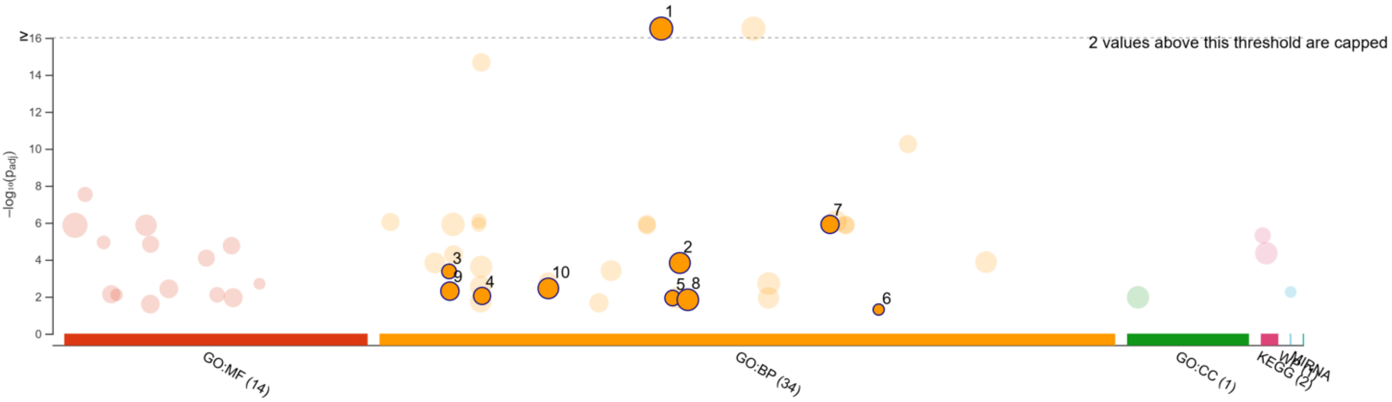



| ID | Source | Term ID | Term Name | $p_{adj}$ (query_1) |
|---|---|---|---|---|
| 1 | GO:BP | GO:0042221 | response to chemical | $2.897×10^{-19}$ |
| 2 | GO:BP | GO:0043436 | oxoacid metabolic process | $1.508×10^{-4}$ |
| 3 | GO:BP | GO:0006749 | glutathione metabolic process | $4.312×10^{-4}$ |
| 4 | GO:BP | GO:0009664 | plant-type cell wall organization | $9.138×10^{-3}$ |
| 5 | GO:BP | GO:0042908 | xenobiotic transport | $1.186×10^{-2}$ |
| 6 | GO:BP | GO:0080162 | endoplasmic reticulum to cytosol auxin transport | $4.991×10^{-2}$ |
| 7 | GO:BP | GO:0070482 | response to oxygen levels | $1.238×10^{-6}$ |
| 8 | GO:BP | GO:0044419 | biological process involved in interspecies interaction between organisms | $1.471×10^{-2}$ |
| 9 | GO:BP | GO:0006790 | sulfur compound metabolic process | $5.013×10^{-3}$ |
| 10 | GO:BP | GO:0019752 | carboxylic acid metabolic process | $3.578×10^{-3}$ |

**Supplementary Figure S2. Gene Ontology enrichment analysis of transcripts contributing to the SA187-associated multi-omics signature in shoots (A) and roots (B).** Gene Ontology (GO) enrichment analysis was performed using g:Profiler on transcripts selected from DIABLO component 2, which predominantly discriminated Mock- and SA187-inoculated plants. The Manhattan plots display significantly enriched functional terms grouped according to annotation source. The y-axis represents the -log10 of the g:SCS-adjusted *P*-value. Circle colour indicates the annotation source (GO:MF in red, GO:BP in orange, GO:CC in green, KEGG in pink, and miRNA in blue), whereas circle size is proportional to the total number of genes annotated to each functional term. Selected significantly enriched GO biological process (GO:BP) terms were highlighted and numbered to facilitate their visualization, with the corresponding terms and adjusted *P*-values reported in the tables below each plot. In shoots (A), selected processes include reproductive shoot system development and floral organ development, together with processes associated with defence, responses to stimuli, and interspecies interactions. In roots (B), selected processes include oxoacid, glutathione, sulphur compound, and carboxylic acid metabolic processes, as well as responses to chemicals and oxygen levels and interspecies interactions. Complete GO enrichment results are provided in Supplementary Tables S1 and S2.
